# Assessing the performance of symbolic regression on the recovery of mechanistic mathematical models of biological systems

**DOI:** 10.64898/2026.12.08.772326

**Authors:** Luis Sordo Vieira, Herbert Sauro, T.J. Sego

## Abstract

Mechanistic mathematical modeling of biological dynamical systems is a commonly used approach to formalize assumptions of the underlying biological system and to make predictions on how to manipulate such system. Such models are often made by rational assumptions of how the system works, with such assumptions often being made under opaque and underinformed conditions due to limited knowledge. Ordinary differential equations offer a commonly used framework to formalize dynamical models in systems biology. Symbolic regression offers a complementary, data-driven approach: search for mathematical expressions that explain observed dynamics while retaining an interpretable form, rather than choosing equations in advance, thus limiting a priori hypotheses of how the system works. However, symbolic regression in the field of system biology is challenged by sparse, noisy, and low-resolution data. To assess the robustness of symbolic regression in systems biology, we tested the performance of symbolic regression against a slate of mechanistic models from a variety of disciplines within systems biology, with increasing constraints related to observation noise, time-resolution, and sampling sparsity. We found that time resolution had the most critical effect on recovery of equations. In a case study using data from *in vitro* experiments in human blood coagulation and a prior model developed from that data, we found that symbolic regression can generate multiple empirically supported mechanistic models that explain clot formation through mechanisms that are distinct from the prior model.

**Significance Statement:** This work demonstrates how symbolic regression, a data-driven method that generates interpretable equations from data, can complement traditional biological modeling, where researchers specify equations based on prior assumptions and limited evidence. By testing the method across biological systems under realistic limitations, we found that insufficient time resolution most strongly prevents accurate recovery of biological models compared to noise or sparse sample size. In human blood-coagulation experiments, symbolic regression identified several plausible models of clot formation that fit the data but proposed mechanisms that are different from a previously developed model. This work demonstrates the value of symbolic regression for revealing alternative biological explanations and also the importance of collecting measurements frequently enough to distinguish among competing mechanistic explanations.

## Introduction

Systems biology seeks mechanistic explanations of how interacting biological objects and processes generate observed dynamic behavior. Constructing mathematical representations of such explanations typically requires specifying model structure followed by estimating model parameters, which is time consuming, tedious, and predisposed towards modeling well-understood mechanisms (streetlight effect). Symbolic regression offers a complementary, data-driven approach: search for mathematical expressions that explain observed dynamics while retaining an interpretable form, rather than choosing equations in advance (1). This approach can help recover kinetic laws, regulatory interactions, and feedback structures directly from time-series data and can mitigate the effects of a priori assumptions of the structure of the underlying biological system. Its impact on model-driven investigations depends on producing equations from observed trajectories that recover the underlying governing relationships that generated those trajectories.

Successful equation recovery under idealized conditions may not translate to realistic measurement in experimental biological contexts. Experimental time series commonly contain observation noise, biological variability, few measurement times, and small sample sizes, all of which can distort derivative estimates used in symbolic regression, obscure weak interactions, and allow multiple equations to explain the same observations. This work asked how far symbolic regression can recover the known governing equations of curated systems-biology models and how that recovery deteriorates as experimentally relevant confounders increasingly degrade observation data. By evaluating candidate equations in a controlled setting, where the true functional form is known, this work sought to distinguish structural recovery from predictive fit and identify model features associated with successful or failed equation recovery.

Sparse identification of nonlinear dynamics (SINDy) established a widely used framework for recovering parsimonious equations from a library of candidate nonlinear functions (2). Applications have extended SINDy to implicit and rational nonlinearities and demonstrated recovery in systems including Michaelis–Menten kinetics, bacterial competence, and yeast glycolysis (3). Subsequent work addressed challenges relevant to biological data. SINDy-PI improved identification of implicit and rational dynamics from limited, noisy observations (4). Weak SINDy reduced reliance on pointwise numerical differentiation using a weak-form formulation (5). These studies demonstrate that governing-equation discovery is feasible in selected biological systems and that algorithmic modifications can improve robustness to common sources of measurement error. In addition to this work, others (6) have used evolutionary algorithms to generate mechanistic models of biochemical reaction networks based on time series data.

Prior work has examined equation discovery under practical experimental biological constraints. Nardini et al. (7) developed a workflow that combines denoising, equation learning, model selection, and post-processing for noisy biological data with limited observation times. Prokop and Gelens (8) evaluated SINDy for biological oscillators under noise, insufficient temporal resolution, high dimensionality, timescale separation, and limited prior knowledge, including an application with experimental yeast glycolytic oscillations. Recent approaches have demonstrated incorporating representation learning, prior biological knowledge, multiscale analysis, analytical-gradient estimation, and neural symbolic regression to address latent structure, sparse observations, network dynamics, and multiscale behavior (9–12). Despite this progress, the literature remains dominated by method-specific demonstrations and relatively small collections of examples (13).

In this work, we developed and applied a systematic, controlled benchmark of symbolic regression for mechanistic systems biology. Our approach evaluates symbolic regression across a curated ensemble of established systems-biology models to investigate its reliability across different kinetic forms, network structures, dimensionalities, and dynamical regimes. Our approach treats empirically relevant degradations as explicit experimental dimensions. We ask the following foundational questions: Across a curated and biologically representative collection of models, when can symbolic regression recover the correct governing equations, when does recovery fail, and how does recovery fail?

## Results

Symbolic regression searches for mathematical expressions that best describe relationships within data. The solution of a symbolic regression problem is a Pareto front that represents the set of optimal equations that balance competing objectives, typically (as in this work) maximizing predictive accuracy while minimizing model complexity. To study symbolic regression across biological domains, we selected ten systems biology models for numerical experiments from BioModels, a repository of (over 1,000, at the time of this writing) curated models maintained according to FAIR (Findable, Accessible, Interoperable, Reproducible) principles (14). Models were selected to represent a diverse collection of modeling applications in systems biology, with at least two state variables (Figure 1). We classified each model rate equation as either “mass action” or “saturating”, the latter of which contains a denominator with at least one state variable when written in a canonical form. The models collectively contained 37 rate equations, with 23 mass action equations and 14 saturating equations (Table 1). We generated synthetic data using each model (henceforth, the “deposited model”) and then tested whether symbolic regression recovers the model. Synthetic data consisted of one or more deposited model trajectories (henceforth, “replicate count”) while sampling each non-zero initial condition from a uniform distribution centered about the initial condition value of the BioModels model specification and with a varying width relative to that value (henceforth, “initial-condition amplitude”).

**Table 1.** Models used in all experiments. All models were taken from BioModels, are specified in SBML, and are listed by persistent BioModels identifier (“ID”). Models were selected across several modeling applications (“Domain”). The number of rate equations is indicated in the column “Eqs.”, with their classification “Mass action” or “Saturating” also indicated. Trajectories were generated from simulation time 0 to the value indicated in column “Final time”, where time units (if any) were adopted from the SBML specification.

| *ID* | *Domain* | *Eqs.* | *Mass action* | *Saturating* | *Final time* | *Ref.* |
|---|---|---|---|---|---|---|
| BIOMD0000000156 | p53 signaling | 3 | 3 | 0 | 19.35 | (15) |
| BIOMD0000000229 | cAMP signaling | 7 | 7 | 0 | 21.43 | (16) |
| BIOMD0000000275 | Somitogenesis | 4 | 2 | 2 | 49.17 | (17) |
| BIOMD0000000292 | Photosynthesis | 3 | 3 | 0 | 504.2 | (18) |
| BIOMD0000000413 | Root gravitropism | 5 | 5 | 0 | 191.7 | (19) |
| BIOMD0000001023 | Cancer immunology | 3 | 2 | 1 | 30.00 | (20) |
| BIOMD0000000891 | Cancer immunotherapy | 3 | 0 | 3 | 525.0 | (21) |
| BIOMD0000000897 | Cancer immunotherapy | 2 | 1 | 1 | 1038 | (22) |
| BIOMD0000001047 | Notch signaling | 4 | 0 | 4 | 33.75 | (23) |
| BIOMD0000000900 | Cancer immunology | 3 | 0 | 3 | 67.92 | (24) |
| **Total** |  | **37** | **23** | **14** |  |  |

**Figure 1.**
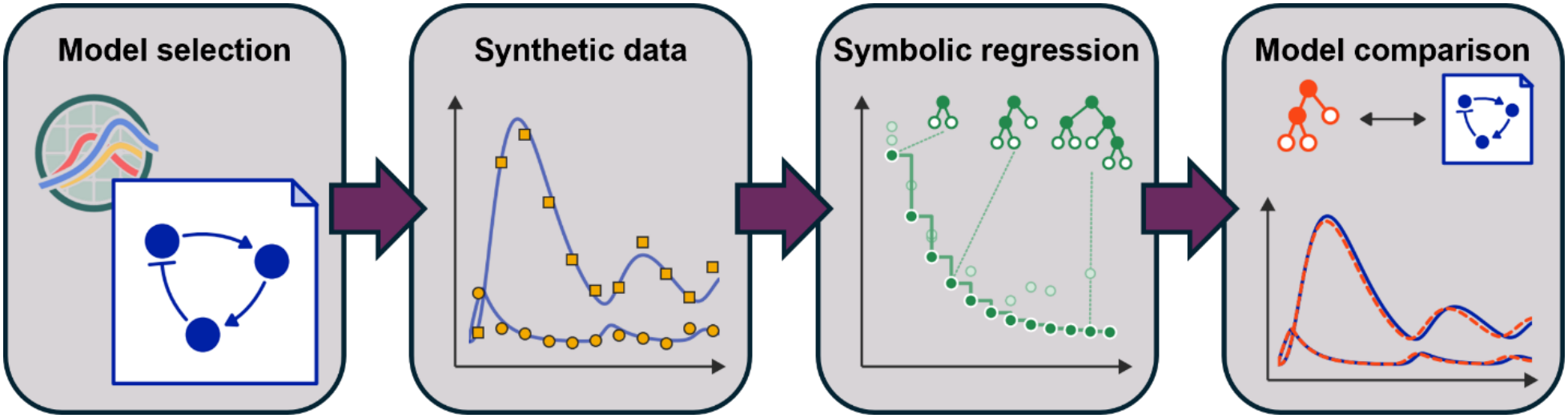
Overview of the experimental steps in this work. **Model selection.** A curated model was selected from the BioModels database. **Synthetic data**. Synthetic data was generated using the selected model. **Symbolic regression**. A set of candidate models is generated from the synthetic data under the multi-objective function of minimizing prediction error and model complexity, forming a Pareto front. **Model comparison**. A selection rule selects a candidate model from the Pareto front and compares its structure to the model from BioModels.

In numerical experiments, we resolved generated models to a canonical form for comparing model structures, computing model complexity, and ranking by accuracy per complexity level. To calibrate the Pareto front, we computed the accuracy of the deposited model when refitted to synthetic data and accepted onto the Pareto front all generated models with accuracy at least as good as the refitted deposited model, and with model complexity no greater than that of the deposited model. For each experiment, we generated a Pareto front in 3 replicates for each model and tested which model equations were recovered. To categorize results, we define the following definitions on the basis of the equations of a deposited model:

*Recovered*: an equation was the most accurate on the Pareto front

*Data-limited loss*: an equation was on the Pareto front but was not the most accurate

*Search-limited loss*: an equation was not on the Pareto front

Our experimental parameters were replicate count, initial-condition amplitude, measurement-time count (uniformly distributed), measurement noise, observation window (i.e., the final simulation time), and step size of a central difference derivate estimator. For more information, see the Materials and Methods section.

### Control

In control experiments, we generated synthetic data from each model with a replicate count of 20, initial-condition amplitude of 25%, measurement-time count of 201, and no measurement noise. Across three replicates, controls recovered 97, 98, and 95 of 111 tested equations. 60 mass action equations were recovered out of 66 in each experimental replicate, and the counts of recovered saturating equations was 37, 38, and 35 out of 42. In the replicate that recovered 97 equations, all equations were recovered for 6 of 10 tested models (losses in BIOMD0000000413, BIOMD0000000891, BIOMD0000000900, and BIOMD0000001023). Of those 9 mass action equations not recovered, 6 were data-limited losses and 3 were search-limited losses, and the 5 saturating equations that were not recovered were search-limited losses.

### Perturbation Experiments

We individually imposed an empirically motivated perturbation in each of our experimental parameters to test degradation of performance in recovered equations compared to control (Figure 2). Degradation extrema were selected to exhaust the degradation targeting at least a 75% reduction in recovered equations compared to control (control range 86% to 88% of equations recovered). Extrema were a replicate count of 1, initial-condition amplitude of 0.05%, measurement-time count of 9, measurement noise of 50%, observation window reduction of 99.9%, and a 25x increase in central difference estimator step increase.

**Figure 2.**
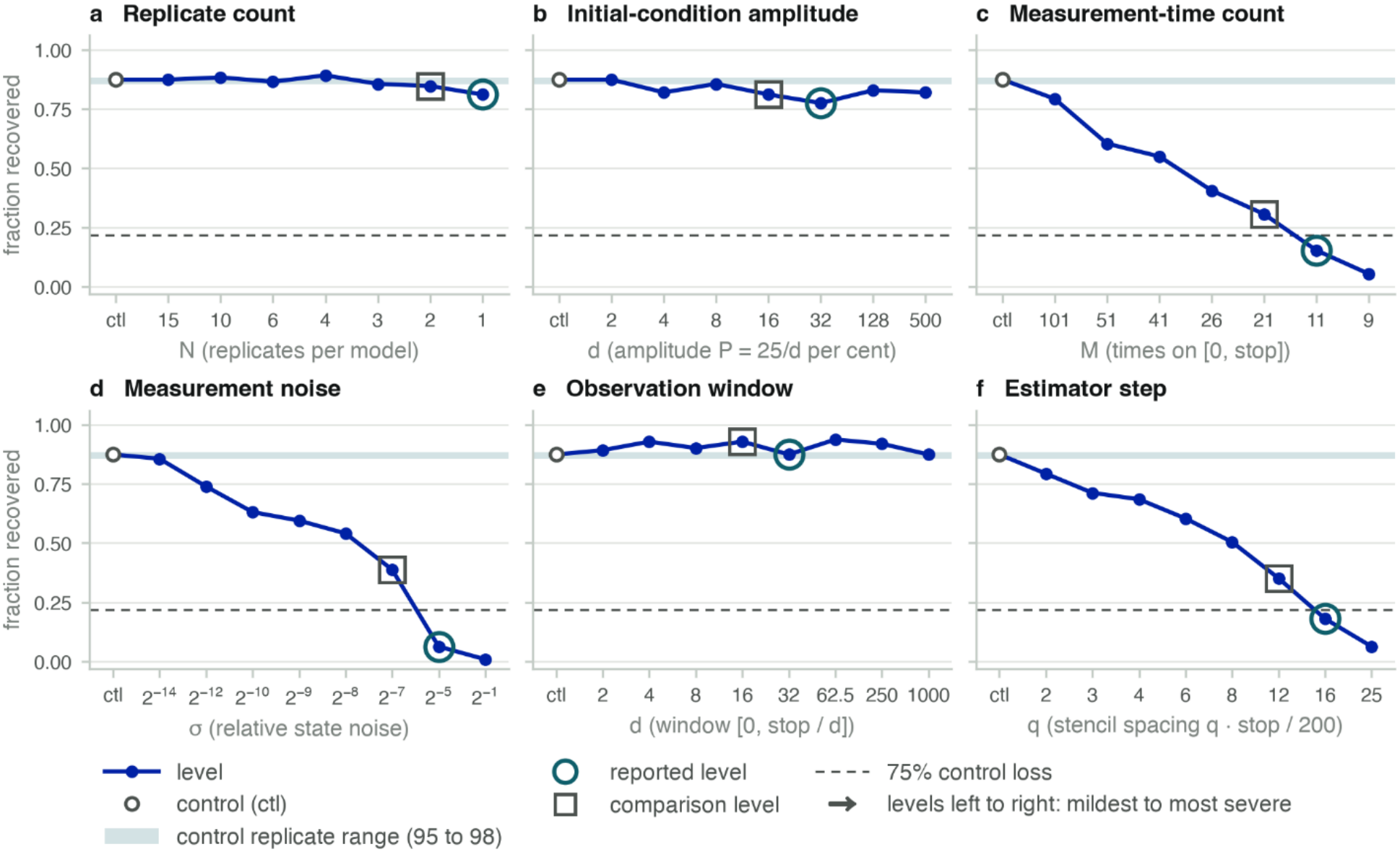
Recovery at each level of six perturbation axes. Each panel reports changes in one experimental parameter of the control. Vertical axes show the fraction of 111 equations (37 model equations over three experimental replicates) that were recovered at each level (blue points and lines). Levels are ordered from mildest (left) to most severe (right). Open gray circles (“ctl”) indicate control. Shade regions indicate the range of three experimental control replicates (95 to 98). Dashed lines indicate 75% loss of equations that were recovered in the control. Circles and squares indicate reported and comparison levels, respectively. The reported level is the mildest level at which recovery is at most 25% of the control count. The comparison level is the next milder level. **a**. Replicate count “N”, the number of trajectories per model. **b**. Initial-condition amplitude “P=25/d” percent. **c**. Measurement-time count “M”, the number of uniform times of measurement over the simulation period “[0, stop]”. **d**. Relative measurement noise σ. **e**. Observation window “[0, stop/d]”. **f**. Estimator step “q”, for a finite-difference stencil spacing “q·stop/200”.

Of the six perturbation axes, only measurement-time count, measurement noise, and central-difference step achieved at least a 75% reduction in recovered equations before exhaustion. Reduction in replicate count had marginal effect until a single replicate and at maximum reduction reduced recovered equations by 7% (90 recovered). Reduction in initial-condition amplitude reduced recovery for all perturbations starting at 25% of control amplitude and at maximum reduced recovered equations by 11% (86 recovered, at 3.1% of control amplitude). Reduction in measurement time count reduced recovery for all perturbations, beginning with a reduction from 201 to 101, with an 94% reduction in recovered equations (16) at 9 measurement times. Measurement noise reduced equation recovery even for relative noise levels on the order of 0.02% relative amplitude (15% lost), with only 1 equation recovered under 50% relative amplitude. Reduction in observation window had marginal effect on the number of recovered equations (minimum 97 recovered over all perturbations). Across 8 reductions in observation window and 3 experimental replicates, 7 rate equations were lost at least once, all of which were saturating equations, and three were lost at any level over all three experimental replicates (BIOMD0000000891 variables “u” and “w”, BIOMD0000001047 variable “delta1”). Increasing estimator step reduced recovered equations over all perturbations, causing a 93% reduction (7 recovered) when increasing estimator step by a factor of 25.

To better understand loss of recovered equations, we evaluated the modality of lost equations for each perturbation axis, focusing on the perturbation value that caused maximum loss and the nearest perturbation value of lesser severity (Figure 3). We denote these values as the “reported” (i.e., maximum loss) and “comparison” perturbation values.

**Figure 3.**
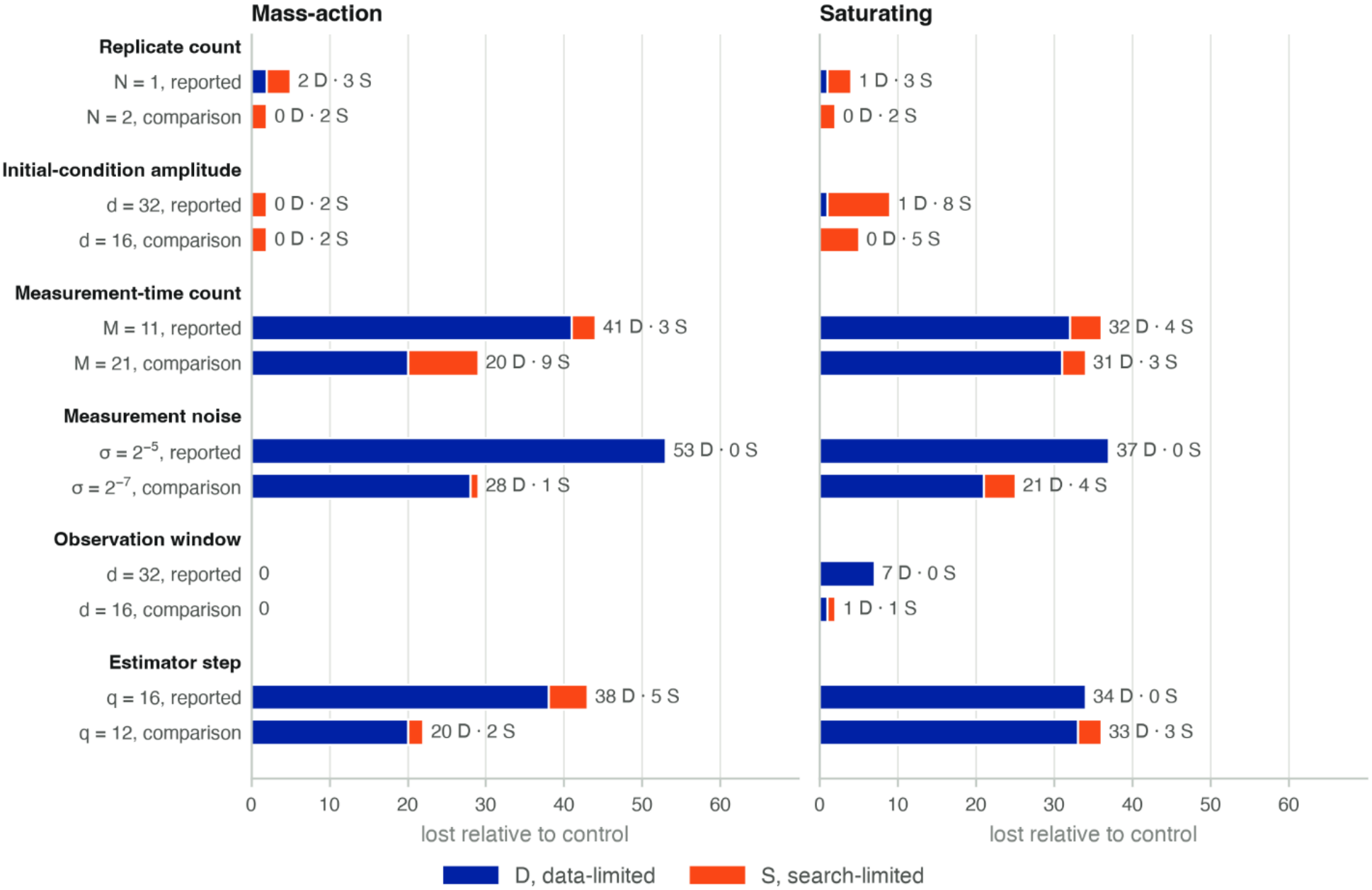
Data-limited and search-limited losses by perturbation axis and kinetic class. Each bar reports the equations that were recovered under the control but not at one level of a perturbation axis. Bars are split into data-limited (“D”, blue) and search-limited (“S”, orange) losses, with counts indicated next to each bar. Left and right panels show losses for mass-action and saturating equations, respectively, over all reported and comparison perturbation levels. Horizontal axis indicates the percent of lost equations that were recovered under the control. Rows are grouped by perturbation axis as listed in Figure 2.

Of the 462 lost equations, 231 were mass-action and 231 saturating. 400 were data-limited losses (202 mass-action, 198 saturating) and 62 were search-limited losses (29 mass-action, 33 saturating). On the measurement-time, noise and estimator-step axes, the six analyzed perturbation values (two per axis) each lost 54 to 90 equations across both kinetic classes, for a total of 422, of which 388 (92%) were data-limited. At the reported values of measurement-time count of 11, measurement noise of 2^-5^ and central-difference step factor of 16, 36, 37 and 34 of the 37 saturating equations recovered in the control were lost, together with 44, 53 and 43 of the 60 mass-action equations recovered in the control, respectively. All 90 lost equations at measurement noise of 2^-5^ were data-limited losses. At measurement-time count of 11 and central difference step factor of 16, the data-limited loss counts were 73 of 80 and 72 of 77, respectively. Search-limited loss counts on these axes were 0 to 7 per value, except at measurement-time count of 21 (12, of which 9 were mass-action). On the technical replicate count, initial-condition amplitude and observation window axes, the six analyzed perturbation values each lost 2 to 11 equations, for a total of 40, of which 29 were saturating. None of these perturbations lost more than 5 mass-action equations (technical replicate count of 1). The share of search-limited losses was 28 of 40 (70%), against 34 of 422 (8.1%) on the measurement-time count, measurement noise and central difference estimator step axes. Search-limited losses were split nearly evenly between saturating (33 of 62) and mass-action (29 of 62) equations.

### Case Study: Generative Modeling with Thromboelastography

Ghetmiri et al. (25) investigated human blood coagulation, focusing on how plasma coagulation factors, platelets, and fibrinolytic activity collectively determined clot formation, strength, and breakdown as measured by thromboelastography (TEG). They performed thrombin-generation and TEG assays using platelet-poor plasma and whole blood from healthy donors and trauma patients, and they validated their predictions across several commonly used TEG assays. They developed rapid, phenomenological transfer-function models in which delayed second-order dynamics represented clot formation and an opposing second-order component represented fibrinolysis, with model parameters inferred from measured blood protein and platelet concentrations and interpreted using a generalized Maxwell viscoelastic framework. We tested whether symbolic regression can generate a model from this TEG data that is equally as accurate as Ghetmiri’s model and implies alternative biological mechanisms that are defensible via published empirical evidence. Ghetmiri’s model of TEG amplitude *y*(*t*) and thrombin level *u*(*t*) can be written as,

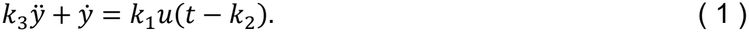

With the published model parameters *k*_1_, *k*_2_, *k*_3_, refitting the model gave R^2^ values of 0.998294–0.999899 across the 10 donors (Figure 4). Ghetmiri’s own evaluation gives R^2^ values of 0.997607–0.998948. Refitting recovers *k*_1_ and *k*_2_ within 1.5% of the published values and *k*_3_ within 13%. We ran 200 symbolic regression iterations (details in Materials and Methods), which gave 464 structurally distinct candidate models. Refitted per donor, 250 held across donors (≥6 of 10 donors, within 0.05 R^2^ of the published model) and 225 held on all 10. Three candidates with 3 coefficients each (the same count as the published model) held on all 10 donors. The first candidate refitted across the 10 donors produced R^2^ values of 0.993230–0.999255:

**Figure 4.**
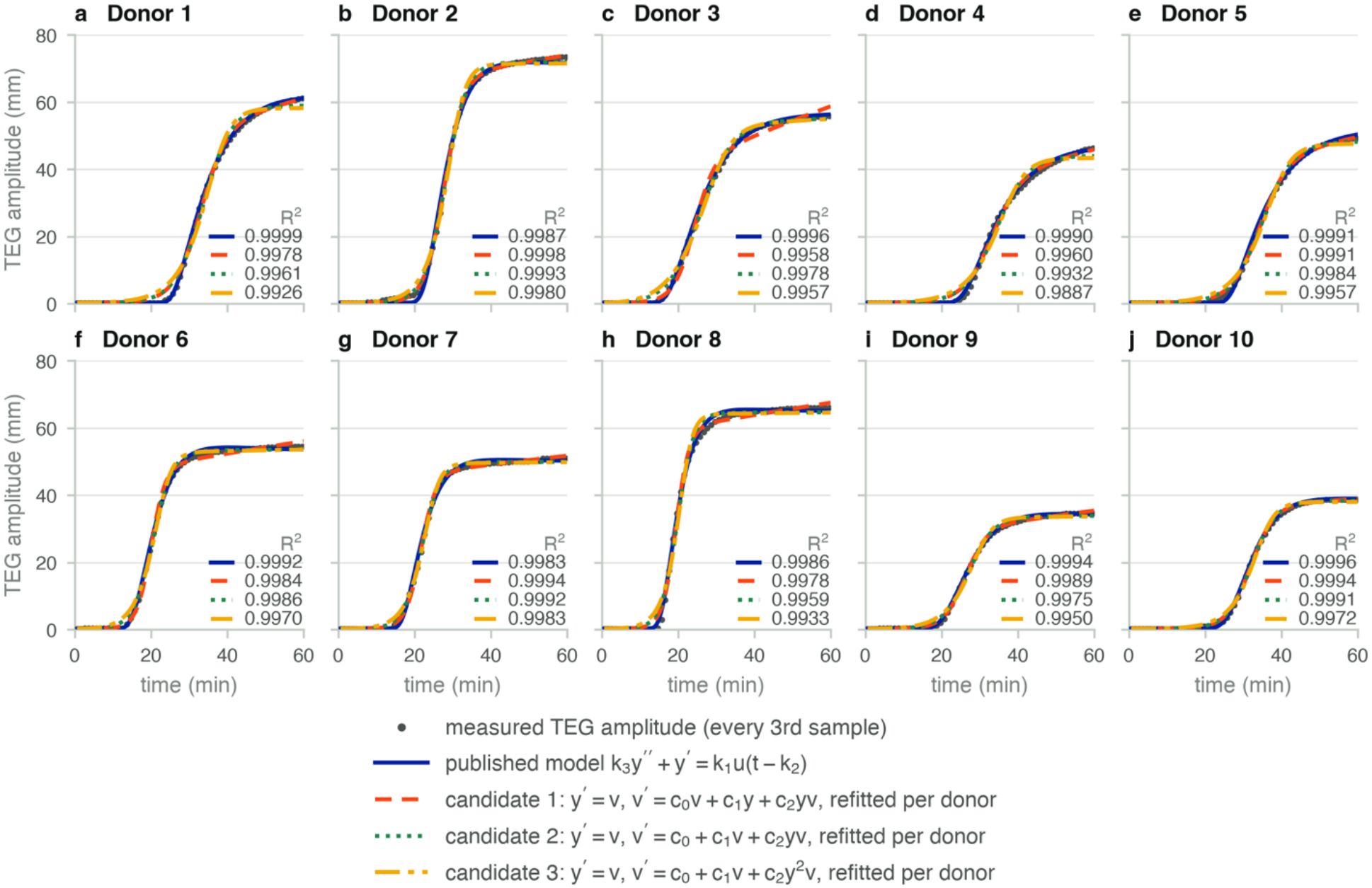
Published and alternative models of TEG data from ten donors. Each panel shows one donor plasma sample and models. Gray points show measured TEG amplitude (every third measurement, 1/3-minute intervals). Solid blue lines show the published model using published model parameters, and other lines show candidate models generated by symbolic regression with coefficients refitted per donor.

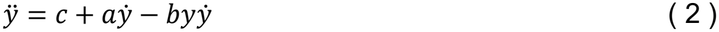

The second candidate refitted across the 10 donors produced R^2^ values of 0.995838–0.999818:

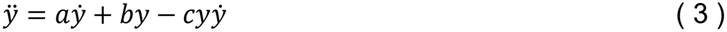

The third candidate refitted across the 10 donors produced R^2^ values of 0.988747–0.998270:

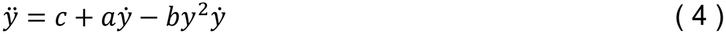

All three describe autocatalytic clot stiffening that is inhibited by formed clot, without any delay or thrombin. Their coefficient signs were the same on every donor. They also fit the published model’s own output (R^2^ ≥ 0.992). Multiple empirical studies support this alternative mechanistic explanation of clot formation. Thrombin feedback activates factor XI (26) and factors V and VIII (27). Fibrin polymers enhance their own processing (28). Fibrin formation inhibits thrombin generation in plasma (29), and fibrin captures thrombin in whole-blood clots (30). Fibrin assembly kinetics can produce a lag, with no delay needed (31).

## Discussion

In this work, we tested the performance of symbolic regression in a controlled environment with varying levels of experimentally relevant perturbations. Namely, we sampled mechanistic mathematical models from BioModels across relevant biological domains and tested whether symbolic regression can recover the equations of the model (“the ground-truth”) with various levels of perturbations or limitations. We find that symbolic regression performs best at recovering equations under conditions that the data is of high time resolution, which is more important than the number of trajectories sampled (Figure 2). Amongst tested perturbations, we did not find any obvious difference between recovering mass-action kinetics vs saturating kinetics. In our case study of clot formation, we found models of clot formation that are either of less or equal complexity and with similar numerical accuracy, to a computational model based on first principles that have different mechanistic interpretations. Importantly, all recovered models are backed by previous evidence.

A potential deliverable of the work presented here is to use symbolic regression on the data generated by a model to test whether there are simpler, or alternative models, with the same accuracy. As seen in the coagulation model case study, symbolic regression can generate alternative models that offer biologically plausible alternatives to the original model. It is important to note that not recovering the “perfect” equations from a simulated model trajectory is not necessarily a deficiency in symbolic regression, but rather that other recovered models should be seen as alternative mechanistic models (or alternative hypotheses) that explain the data just as well. Thus, symbolic regression can be seen as a tool to generate alternative hypotheses that explain the data.

Although this work presents a study of the performance of symbolic regression in a highly controlled scenario (where the underlying equations are known), this work has limitations. How well symbolic regression performs in the case of low temporal resolution (such as mouse experimental models where 3-5 timepoints are common) is not tested here. It is also important to note that the studies varying performance under noisy data (in Figure 2), assumed a normal distribution. Future work should assess whether the recovery performance of symbolic regression diminishes when noise is sampled from other distributions. The current approach generates a purely mathematical representation of the model using symbolic regression. However, the originating BioModels are expressed in SBML, a more biologically orientated format that is more easily understood by non-mathematical researchers. A possible future project is to devise an approach that can convert the mathematical result of symbolic regression back to a biological interpretation. Lastly, this work focused on ordinary differential equations. How well symbolic regression performs under other mathematical frameworks, such as stochastic differential equations, remains untested in this work.

Finally, symbolic regression can be seen as an extra tool in the modeler’s arsenal. We argue that symbolic regression should be tested on proposed ordinary differential equations to generate alternative models on the Pareto front and assess whether the other models are mechanistically plausible. This approach is consistent with treating models as hypotheses (as in strong inference framework proposed by Ganusov (32), and reframing model validation as attempts to refute the proposed model. Future work should include generating systematic ways to propose experiments to try to disprove proposed alternative models by symbolic regression, bringing model development closer towards the scientific method where one tries to disprove a hypothesis.

## Materials and Methods

Each equation was fitted separately with symbolic regression provided by PySR 2.3.0. The inputs were all dynamic species of the model. Technical replicates were generated by sampling initial conditions about the initial value specified in the BioModels model specification with a uniform distribution (*i*.*e*., *y*(0) = (1 + *u*)*Y*(0), *u*∼*U*(−*P, P*), *P* ∈ (0, 1) ). The regression target was the central difference estimate on the sample measurement times. The search used the binary operators +, −, ×, ÷, Float64 precision, maximum expression size 30, 93 populations, squared-error loss, BFGS constant optimization at every iteration with at most 100 iterations, and a 180 s limit per equation. Each search was performed in four independent restarts. All PySR hall-of-fame rows of the restarts formed a candidate set. Each candidate was reduced to its canonical form and refitted by Levenberg–Marquardt, where the loss function was the mean squared difference of the refitted model and estimated derivative across all trajectories, normalized by the variance of the trajectories. A candidate was selected when it had the fewest free coefficients (ties broken by node count, then loss) whose relative loss was within (1 + 10^-3^)*L*, where *L* is the loss of the deposited equation’s canonical form refitted on the same data.

To compute a canonical form, an expression is parsed with every floating-point constant converted to an exact rational number, combined into a single fraction of two polynomials in the species variables, reduced so that numerator and denominator share no common polynomial factor, and expanded. Numerator and denominator are then divided by the coefficient of the denominator’s leading monomial (monomials ordered by total degree) so that the denominator is monic. The canonical form is the resulting set of numerator monomials, leading denominator monomial, and remaining denominator monomials, with every coefficient other than the leading 1 replaced by a free parameter.

Models from BioModels were selected to represent a broad range of modeling applications. Models were selected that contained no transcendental function in any rate equation, were specified in the Systems Biology Markup Language (33), were previously curated and verified reproducible by the BioModels team, and contained less than 10 variables. SBML boundary species were treated as constant and not targeted for symbolic regression (BIOMD0000000292, species ADP, Y and NADP). The final simulation time for each model was calculated by simulating the model from its nominal initial conditions over successively longer windows (10^-3^ to 10^7^ time units, in powers of ten) until it either settled or completed at least three oscillation cycles. For a model that settled, the final time was its settling time divided by 0.6, so that the transients filled 60% of the simulated period, where settling time is the earliest time after which every species stayed within 2% of its final value. For a model that oscillated without settling, the final time was calculated as three cycles, measured as how often each species crossed its mean. These rules were applied for 9 of the 10 models. The tenth, BIOMD0000001023, used a final time of 30 that was read off a figure (Figure 5) of its publication. Time units were assumed from the SBML specification.

All software and analyses were implemented in Python 3.11.15 and used the Python packages pysr 2.3.0 (34), libroadrunner 2.10.0 (35), sympy 1.14.0 (36), numpy 2.4.6, and scipy 1.17.1. Code generation and literature search were assisted by the NVIDIA Nemotron 3 Super, Anthropic Opus 5.5, and OpenAI GPT-5.6 Sol large language models.

## Acknowledgments

Research was sponsored by the Army Research Office and was accomplished under Grant Number W911NF-26-1-A264 (PIs: Sego and Sordo Vieira). The views and conclusions contained in this document are those of the authors and should not be interpreted as representing the official policies, either expressed or implied, of the Army Research Office or the U.S. Government. The U.S. Government is authorized to reproduce and distribute reprints for Government purposes notwithstanding any copyright notation herein. Sordo Vieira was also supported by the National Institute Of Allergy And Infectious Diseases of the National Institutes of Health under Award Number K25AI175668. The content is solely the responsibility of the authors and does not necessarily represent the official views of the National Institutes of Health. Sordo Vieira also acknowledges support from the National Institute for Theory and Mathematics in Biology through the National Science Foundation (grant number DMS-2235451) and the Simons Foundation (grant number MP-TMPS-00005320). Herbert M Sauro was supported by NIH Biomedical Imaging and Bioengineering award P41 EB023912 through the Center for Reproducible Biomedical Modeling. The authors acknowledge University of Florida IT Research Computing for providing computation resources and support that have contributed to the research results reported in this publication. The authors are also grateful for the University of Florida Emerging Pathogens Institute for providing access to their High-Performance Computing Resources.

## References

1. Makke N, Chawla S. Interpretable scientific discovery with symbolic regression: a review. Artif Intell Rev. 2024 Jan;57(1):2.

2. Brunton SL, Proctor JL, Kutz JN. Discovering governing equations from data by sparse identification of nonlinear dynamical systems. Proc Natl Acad Sci USA. 2016 Apr 12;113(15):3932–7.

3. Mangan NM, Brunton SL, Proctor JL, Kutz JN. Inferring biological networks by sparse identification of nonlinear dynamics. IEEE Trans Mol Biol Multi-Scale Commun. 2016 Jun;2(1):52–63.

4. Kaheman K, Kutz JN, Brunton SL. SINDy-PI: a robust algorithm for parallel implicit sparse identification of nonlinear dynamics. Proc Math Phys Eng Sci. 2020 Oct 7;476(2242):20200279.

5. Messenger DA, Bortz DM. Weak SINDy: Galerkin-Based Data-Driven Model Selection. Multiscale Model Simul. 2021 Jan;19(3):1474–97.

6. Tatka LT, Smith LP, Sauro HM. Speciated evolution of oscillatory mass-action chemical reaction networks. BioRxiv. 2025 Apr 16;

7. Nardini JT, Lagergren JH, Hawkins-Daarud A, Curtin L, Morris B, Rutter EM, et al. Learning Equations from Biological Data with Limited Time Samples. Bull Math Biol. 2020 Sep 9;82(9):119.

8. Prokop B, Gelens L. From biological data to oscillator models using SINDy. iScience. 2024 Apr 19;27(4):109316.

9. Sadria M, Swaroop V. Discovering governing equations of biological systems through representation learning and sparse model discovery. NAR Genom Bioinform. 2025 Jun;7(2):lqaf048.

10. Muhammed I, Manias DM, Goussis DA, Hatzikirou H. Data-driven identification of biological systems using multi-scale analysis. PLoS Comput Biol. 2025 Nov 6;21(11):e1013193.

11. Yu Z, Ding J, Li Y. Discovering network dynamics with neural symbolic regression. Nat Comput Sci. 2026 Feb;6(2):156–68.

12. Forootani A, Kapadia H, Chellappa S, Goyal P, Benner P. Equation discovery: performing sparse regression (SINDy) on the refined analytical gradients. Int J Syst Sci. 2026 Feb 16;1–36.

13. Prokop B, Gelens L. Data-driven discovery of dynamical models in biology. Nat Rev Phys. 2026 Jun 25;

14. Wilkinson MD, Dumontier M, Aalbersberg IJJ, Appleton G, Axton M, Baak A, et al. The FAIR Guiding Principles for scientific data management and stewardship. Sci Data. 2016 Mar 15;3:160018.

15. Geva-Zatorsky N, Rosenfeld N, Itzkovitz S, Milo R, Sigal A, Dekel E, et al. Oscillations and variability in the p53 system. Mol Syst Biol. 2006 Jun 13;2:2006.0033.

16. Ma L, Iglesias PA. Quantifying robustness of biochemical network models. BMC Bioinformatics. 2002 Dec 13;3:38.

17. Goldbeter A, Pourquié O. Modeling the segmentation clock as a network of coupled oscillations in the Notch, Wnt and FGF signaling pathways. J Theor Biol. 2008 Jun 7;252(3):574–85.

18. Rovers W, Giersch C. Photosynthetic oscillations and the interdependence of photophosphorylation and electron transport as studied by a mathematical model. BioSystems. 1995 Jan;35(1):63–73.

19. Band LR, Wells DM, Larrieu A, Sun J, Middleton AM, French AP, et al. Root gravitropism is regulated by a transient lateral auxin gradient controlled by a tipping-point mechanism. Proc Natl Acad Sci USA. 2012 Mar 20;109(12):4668–73.

20. Alharbi SA, Rambely AS. A New ODE-Based Model for Tumor Cells and Immune System Competition. Mathematics. 2020 Aug 4;8(8):1285.

21. Khajanchi S. Stability Analysis of a Mathematical Model for Glioma-Immune Interaction under Optimal Therapy. International Journal of Nonlinear Sciences and Numerical Simulation. 2019 May 26;20(3–4):269–85.

22. Khajanchi S, Ghosh D. The combined effects of optimal control in cancer remission. Appl Math Comput. 2015 Nov;271:375–88.

23. Collier JR, Monk NA, Maini PK, Lewis JH. Pattern formation by lateral inhibition with feedback: a mathematical model of delta-notch intercellular signalling. J Theor Biol. 1996 Dec 21;183(4):429–46.

24. Bianca C, Pappalardo F, Pennisi M, Ragusa MA. Persistence analysis in a Kolmogorov-type model for cancer-immune system competition. AIP; 2013. p. 1797–800.

25. Ghetmiri DE, Venturi AJ, Cohen MJ, Menezes AA. Quick model-based viscoelastic clot strength predictions from blood protein concentrations for cybermedical coagulation control. Nat Commun. 2024 Jan 5;15(1):314.

26. Gailani D, Broze GJ. Factor XI activation in a revised model of blood coagulation. Science. 1991 Aug 23;253(5022):909–12.

27. Mann KG, Brummel K, Butenas S. What is all that thrombin for? J Thromb Haemost. 2003 Jul;1(7):1504–14.

28. Ruf W, Bender A, Lane DA, Preissner KT, Selmayr E, Müller-Berghaus G. Thrombin-induced fibrinopeptide B release from normal and variant fibrinogens: influence of inhibitors of fibrin polymerization. Biochim Biophys Acta. 1988 May 12;965(2–3):169–75.

29. de Bosch NB, Mosesson MW, Ruiz-Sáez A, Echenagucia M, Rodriguez-Lemoin A. Inhibition of thrombin generation in plasma by fibrin formation (Antithrombin I). Thromb Haemost. 2002 Aug;88(2):253–8.

30. Zhu S, Lu Y, Sinno T, Diamond SL. Dynamics of Thrombin Generation and Flux from Clots during Whole Human Blood Flow over Collagen/Tissue Factor Surfaces. J Biol Chem. 2016 Oct 28;291(44):23027–35.

31. Weisel JW, Nagaswami C. Computer modeling of fibrin polymerization kinetics correlated with electron microscope and turbidity observations: clot structure and assembly are kinetically controlled. Biophys J. 1992 Jul;63(1):111–28.

32. Ganusov VV. Strong Inference in Mathematical Modeling: A Method for Robust Science in the Twenty-First Century. Front Microbiol. 2016 Jul 22;7:1131.

33. Hucka M, Bergmann FT, Chaouiya C, Dräger A, Hoops S, Keating SM, et al. The systems biology markup language (SBML): language specification for level 3 version 2 core release 2. J Integr Bioinform. 2019 Jun 20;16(2).

34. Tonda A. Review of PySR: high-performance symbolic regression in Python and Julia. Genet Program Evolvable Mach. 2025 Jun;26(1):7.

35. Welsh C, Xu J, Smith L, König M, Choi K, Sauro HM. libRoadRunner 2.0: a high performance SBML simulation and analysis library. Bioinformatics. 2023 Jan 1;39(1).

36. Meurer A, Smith CP, Paprocki M, Čertík O, Kirpichev SB, Rocklin M, et al. SymPy: symbolic computing in Python. PeerJ Computer Science. 2017 Jan 2;3:e103.

